# Extensive lipid remodelling in the veins of a wounded plant

**DOI:** 10.64898/2026.12.17.774777

**Authors:** Hugo Morin, Julien Boccard, Rémy Marcellin-Gros, Edward E. Farmer, Jean-Luc Wolfender

## Abstract

1. Signals generated in wounded leaves propagate through the plant vasculature to activate the distal synthesis of jasmonoyl-isoleucine (JA-Ile), a potent, lipid-derived inducer of plant defence responses.
2. To obtain an unbiased and untargeted overview of metabolite changes in the primary veins of *Arabidopsis thaliana* upon wounding, UHPLC-HRMS/MS metabolomics was employed with a particular focus on apolar to semi-polar constituents, including lipids. The resulting data were analysed using iAMOPLS-based multivariate decomposition of temporal effects, feature-based molecular networking, and MS²-based metabolite annotation.
3. Joint analysis of positive- and negative-ionisation datasets highlighted three major wound-responsive temporal trajectories from predictive component scores (tps). These accounted for 13.5%, 7.0%, and 4.2% of the total metabolomic variability, respectively. Tp1 and tp2 revealed lipid remodelling processes some of which persisted for at least 90 min after wounding, extending well beyond the transient JA-Ile peak observed at 10 min.
4. The extent of lipid remodelling in veins distal to wounds far exceeded the narrow range of molecules known to be associated with JA-Ile synthesis. Unlike previous reports concerning damaged leaves, we found evidence for decreases in oxygenated lipid species in the vasculature. Among the molecules responding to wounding were numerous non-bilayer lipids and other lipids including glucuronosyldiacylglycerols, some of which have not been associated previously with wound responses.

## Introduction

Most textbook figures illustrating hormone biosynthesis are simple, beginning with an initial substrate and ending with the final compound, the hormone. Between the two molecules are intermediates, all of which are chemically related to the final product. This can give the impression that, upon a stimulus, the synthesis of the hormone is an event which is largely isolated and independent from general cell metabolism. How many other metabolic events take place between the application of a stimulus and the subsequent accumulation and turnover of a given hormone? Do other compounds display temporal dynamics that mirror those of the hormone?

The wound-induced synthesis of the lipid-derived plant hormone jasmonoyl-isoleucine (JA-Ile) provides a means of addressing these questions. JA-Ile has a well-defined biology, acting as a potent regulator of defence gene expression and affecting the activity of a distinct set of genes (Howe et al., 2018). The levels of this triunsaturated fatty acid-derived compound are low in undamaged leaves, whereas its precursors, including the cyclopentenone 12-oxo-phytodienoic acid (OPDA), are present in the resting leaf and can be mobilised in response to signals emanating from wounded leaves (Wasternack and Feussner, 2018; Morin et al., 2023).

Part of what makes JA-Ile an interesting molecule in studies of hormone synthesis is that its accumulation takes place not only in wounded tissues but also in distal leaves far from sites of wounding (Glauser et al., 2009; Koo et al., 2009). This process requires the propagation of electrical signals from wound sites to distal leaves (Mousavi et al., 2023), a mechanism involving mobile proteinaceous Ricca’s factors that contribute to long-distance electrical signalling (Gao et al., 2023). The undamaged leaves of plants that cannot generate long-distance electrical signals in response to wounding do not produce JA-Ile and levels of JA-Ile precursor lipids remain stable (Mousavi et al., 2013; Morin et al., 2023). This means that JA-Ile synthesis can be studied in tissues remote from wounds. However, in the leaves of *Arabidopsis thaliana*, the biosynthetic routes to JA-Ile synthesis differ between vascular and non-vascular tissues. This, together with the fact that different lipoxygenase isoforms operate to oxygenate triunsaturated fatty acid precursors of JA-Ile in these two tissue types (Chauvin et al., 2013, Chauvin et al., 2016), complicates the analysis of JA-Ile synthesis.

Previous work by Vu et al. (2014) provided a comprehensive characterization of lipid remodelling in wounded Arabidopsis leaves, revealing extensive accumulation of oxidized galactolipids and phospholipids at the site of tissue damage. In contrast, the present study focuses on distal vascular tissues that perceive systemic wound signals rather than experiencing direct injury, thereby addressing a fundamentally different biological process associated with long-distance signalling and systemic jasmonate responses. In terms of mass, non-vascular tissues such as the mesophyll typically exceed that of the vasculature. Therefore, metabolomic analyses of whole leaves are commonly dominated by molecules derived from non-vascular tissues, potentially obscuring the discovery of rapid, wound-induced metabolomic responses in the vasculature. To overcome these problems, we previously developed a method allowing the isolation of primary leaf veins from *Arabidopsis thaliana* plants (Farmer and Kurenda, 2018). This protocol provides sufficient tissue for targeted metabolomic analyses and revealed that the galactolipid *sn*-2-O-(cis-12-oxo-phytodienoyl)-*sn*-3-O-(β-galactopyranosyl) glyceride (*sn*-2-OPDA-MGMG) was depleted in concert with OPDA when electrical signals produced by wounded leaves reached distal leaves (Morin et al., 2023).

Studying hormone synthesis at a distance from an abrupt stimulus and in a restricted range of cell types provides the opportunity to use untargeted UHPLC-HRMS/MS metabolomics to investigate changes in the metabolic landscape associated with the wound-induced synthesis of a defence hormone. However, the large number of features detected by mass spectrometry and the complexity of their temporal responses make it challenging to uncover coordinated metabolite dynamics (Boccard et al., 2016). Moreover, while positive and negative ionisation modes provide complementary coverage of the metabolome, integrating both modes results in high-dimensional datasets that are difficult to interpret comprehensively (Creydt & Fischer, 2017). In this context, integrative Analysis of Variance-Multiblock Orthogonal Partial Least Squares (iAMOPLS) provides a relevant framework for analysing data acquired from multiple analytical sources (De Figueiredo et al., 2025).

By jointly modelling positive and negative ionisation (PI and NI) data, iAMOPLS can extract components highlighting major temporal trajectories and rank measured signals according to their contribution to each of them. Structural relationships between these features can then be investigated using molecular networking, which organises compounds according to similarities in their MS² fragmentation spectra and supports the identification of molecular families (Nothias et al., 2020). Complementary computational annotation using SIRIUS (Dührkop et al., 2019), including CANOPUS-based chemical class prediction (Dührkop et al., 2021), provides further structural information. Together, these approaches offer a way to connect temporal behaviour with chemical relationships within complex untargeted datasets. In the present work, we sought to determine how extensively the metabolism of distal primary veins is remodelled during the first 90 min following wounding. Features detected by

UHPLC-HRMS/MS in PI and NI modes were analysed jointly using iAMOPLS-based multivariate decomposition of temporal effects and subsequently explored through molecular networking and MS²-based annotation. More specifically, we asked whether metabolites from distinct chemical classes shared common temporal responses and whether these associations could reveal metabolic processes beyond the canonical jasmonate response. Given the lipid origin of jasmonates (Wasternack and Feussner, 2018), the resulting temporal patterns were examined with particular attention to lipid metabolites.

## Materials and Methods

### Plants, growth conditions and wounding

*Arabidopsis thaliana* (L.) Heynh. ecotype Columbia (Col-0) plants were cultivated in 7 cm diameter pots containing standard soil under controlled growth conditions. Plants were grown 6 weeks to maximize vein integrity during the extraction process. Prior to sowing, seeds were stratified at 5 °C for 2 days to promote uniform germination. Plants were maintained under a short-day photoperiod of 10 h light/14 h dark with a light intensity of 100 μE m⁻² s⁻¹, relative humidity of 70%, and a temperature regime of 22 °C during the day and 18 °C at night. Mechanical wounding was performed using metal forceps. Leaf 8 was wounded by crushing approximately 30% of the apical lamina. Distal metabolic responses were assessed in the primary vein of connected leaf 13. Control samples consisted of unwounded primary veins of leaves 8-11 from the same plants. Wounding was completed in less than 10 seconds, and timing of the experiment started immediately after. Primary veins were extracted following protocol 2 as described in Farmer and Kurenda (2018).

### Sample preparation

Primary veins were finely ground using a pellet pestle in Eppendorf tubes pre-stored in liquid nitrogen. Approximately 20 mg of fresh tissue was precisely measured for each biological replicate. Vein samples were kept frozen at -80°C to prevent any thawing prior to the addition of extraction solvent. Metabolites were extracted after adapting the protocol of Glauser et al. (2013) using ethyl acetate:formic acid (99.5:0.5, v/v).

### UHPLC-HRMS/MS metabolite profiling

Untargeted metabolomic analyses were performed using an Orbitrap Exploris 120 mass spectrometer (Thermo Scientific) equipped with a heated electrospray ionisation source (HESI-I), interfaced with a Vanquish Horizon ultra-high-performance liquid chromatography (UHPLC) system (Thermo Scientific). The mass spectrometer was operated with the following source parameters: spray voltage of +3.5 kV (positive mode) and −2.0 kV (negative mode); ion transfer tube temperature, 320 °C; vaporizer temperature, 320 °C; S-lens RF level, 45 (arbitrary units); sheath gas flow rate, 35 (arbitrary units); sweep gas flow rate, 1 (arbitrary units); and auxiliary gas flow rate, 10 (arbitrary units). Instrument control and data acquisition were performed using Xcalibur software (version 4.6, Thermo Scientific). Full MS scans were acquired at a resolution of 30,000 full width at half maximum (FWHM) at *m/z* 200, while MS/MS scans were acquired at 15,000 FWHM over a mass range of *m/z* 100–1000. Acquisition settings included: one microscan; injection time of 200 ms; RF lens setting of 70%; automatic gain control (AGC) target set to 300% (custom normalized); maximum injection time of 130 ms; and data collected in profile mode. The internal calibrant EASY-IC™ was enabled. Dynamic exclusion parameters were configured as follows: exclusion after one occurrence, exclusion duration of 5 seconds, and mass tolerance window of ±10 ppm. Isotopes (assigned and unassigned) were excluded, with an exclusion window of 8 *m/z* for unassigned isotopes. The desired apex window was set to 50%, and an intensity threshold of 2.5 × 10⁵ was applied. A targeted mass exclusion list was also employed. Analytes were separated on an ACQUITY UPLC BEH C18 column (2.1 × 100 mm, 1.7 μm particle size; Waters Corporation, Milford, MA, USA). The mobile phase consisted of solvent A (0.1% formic acid in water, v/v) and solvent B (0.1% formic acid in acetonitrile, v/v). The flow rate was set at 500 μL min⁻¹. The gradient program was as follows: 5% B at 0 minutes, linearly increased to 100% B over 17 minutes, held at 100% B for 1 minute, followed by re-equilibration to 5% B. The injection volume was 5 μL. JA-Ile was purchased from Cayman Chemicals (Cayman Chemical, Ann Arbor, MI, USA). Standards for MGMGs were from Morin et al. (2023).

### MS Data processing

Raw data files were converted and processed using mzmine software (version 4.5.0) (Schmid et al., 2023). In negative ionisation mode, MS1 and MS2 intensity thresholds were set to 5 × 10⁵ and 0, respectively; in positive ionisation mode, they were 1 × 10⁶ and 0. Chromatogram building was performed using the ADAP chromatogram builder module, connecting data points from at least four consecutive scans. Chromatograms were deconvoluted into individual peaks using the wavelet algorithm. When isotopic patterns were detected, isotopes were grouped based on the monoisotopic ion (lowest *m/z* value). The resulting features, characterised by their *m/z*, retention time (RT), and peak area, were aligned into a feature table, which was subsequently exported for molecular networking and structural annotation. All parameters for chromatogram building, deconvolution, isotope grouping, and alignment were configured according to Rutz et al. (2022). Feature-based molecular networks (FBMNs) were generated using the Global Natural Products Social Molecular Networking (GNPS) platform (Nothias et al., 2020) and visualised in Cytoscape (v3.10.3) for both ionisation modes. Metabolite annotation relied mainly on SIRIUS (v6.1.1; Dührkop et al., 2019), while available spectral matches against GNPS databases were also considered to support annotations. Chemical class predictions were obtained using CANOPUS (Dührkop et al., 2021), and lipid-related classes were examined using a prediction confidence threshold of ≥ 0.80. Following data processing and filtering, features from both ionisation modes were combined into a dataset containing 1,329 features. Temporal variation was assessed by comparing mean feature abundances across the four sampling time points (0, 10, 30 and 90 min). For each feature with positive mean abundances at all four time points, the maximum mean abundance was divided by the minimum mean abundance. Features with a ratio greater than 1.5 were considered temporally varying for descriptive purposes. Features with zero mean abundance at one or more time points were excluded from this calculation. The 1.5-fold threshold was not used to filter features prior to multivariate analysis.

### Data modelling by iAMOPLS

Integrative AMOPLS (iAMOPLS) was computed after unit variance scaling under the MATLAB® 8 environment (The MathWorks, Natick, USA) using the Open Chemomics Toolbox (De Figueiredo, 2023). A one-factor iAMOPLS model was built using *Time* as a fixed effect with four levels (0, 10, 30, and 90 min after wounding), allowing *Time*-related variation to be explicitly separated from residual variability simultaneously in both ionisation modes. A series of 10^3^ random permutations were performed to validate the model and assess statistical significance. Model performance, variance decomposition, and statistical significance are summarized in Table S1.

### Graphical analyses

Visualization of semi-quantitative data and analysis of time-dependent trends in metabolites of interest were performed using GraphPad Prism 10 (GraphPad Software, San Diego, CA, USA).

## Results

As shown in Figure 1A, leaf 8 of adult-phase Arabidopsis plants was wounded, and primary veins were extracted from leaf 13 at 10, 30 and 90 min post-wounding. Control samples (t0) consisted of primary veins collected from unwounded leaves 8–11. Following data processing and filtering, the untargeted UHPLC-HRMS/MS metabolomic dataset comprised 1,329 features, each assigned to a unique ID number. Of these, 783 were detected in NI mode and 546 in PI mode, corresponding to IDs 1–783 and non-consecutive IDs ranging from 784 to 1423, respectively. Of the 1,329 detected LC-MS features, 863 (64.9%) displayed greater than 1.5-fold variation in mean abundance in at least one pairwise comparison across the four sampling time points. This threshold was used only as a benchmark to assess temporal variation and not as a feature-filtering criterion. Representative chromatograms in both ionisation modes revealed the accumulation of jasmonate family members, including JA-Ile, following wounding (Fig. S1).

**Fig. 1.**
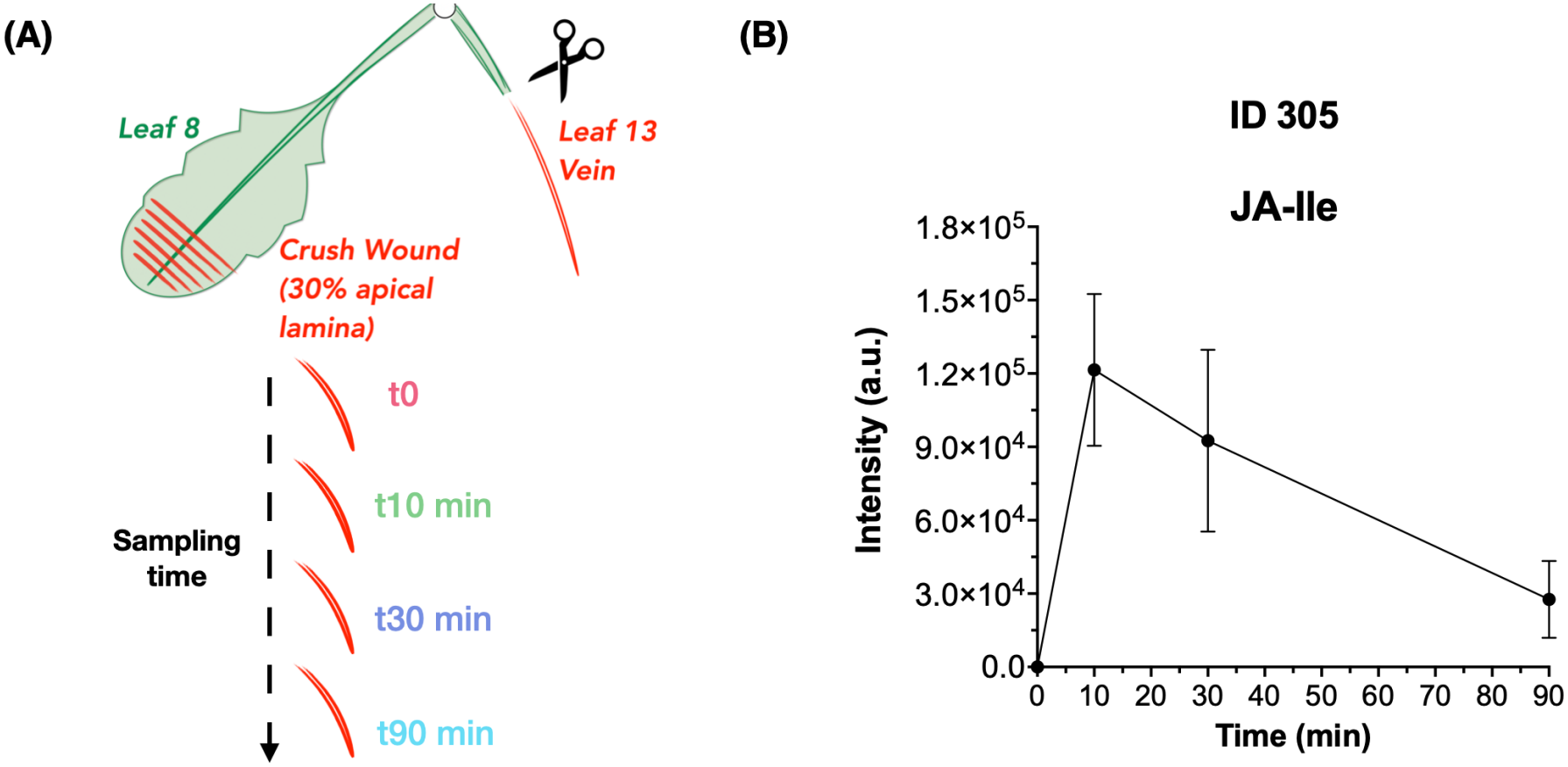
Experimental design and temporal kinetics of JA-Ile. **(A)** Experimental design illustrating distal vein sampling at 0, 10, 30, and 90 min following wounding. **(B)** Semi-quantitative (MS peak area) temporal JA-Ile (ID 305) accumulation measured by UHPLC-HRMS/MS in distal veins following wounding. Data are shown as mean ± SD (n = 3). The JA-Ile kinetic profile was consistent with Morin et al. (2023).

To assess variability driven by the wound response, the two datasets were subsequently integrated using the multiblock iAMOPLS approach. We then sought to uncover major temporal trajectories within the untargeted metabolomic dataset and to identify metabolites displaying kinetics similar to the JA-Ile response. Joint analysis of the PI and NI datasets highlighted three predictive components (tp1, tp2 and tp3), accounting for 13.5%, 7.0% and 4.2% of the total variability, respectively. In Figure 2, predictive component scores (tps) are reported as mean values for each time point with their standard deviations. Each component can be interpreted directly or by considering its symmetric counterpart to reveal trends of increase or decrease, thereby defining six distinct trajectories of metabolite response.

**Fig. 2.**
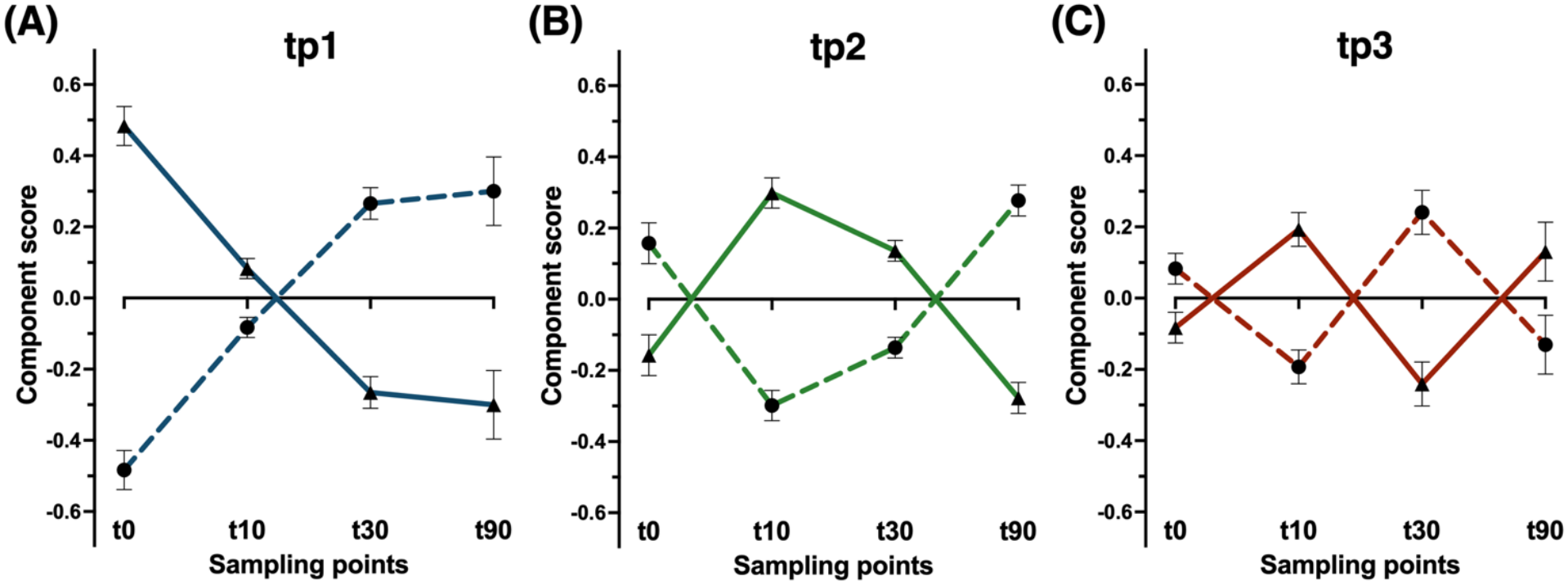
Major temporal trajectories identified by joint iAMOPLS analysis of PI and NI datasets. **(A–C)** Integration of positive and negative ionisation LC–MS datasets highlighted three major predictive components: tp1 (A), tp2 (B), and tp3 (C). These average observation scores describe the main metabolic trajectories following wounding in veins distal to wounds. Each temporal component summarizes one major kinetic pattern explaining the temporal variability of the dataset. Solid lines represent the trajectory positively associated with a given component, whereas dashed lines represent anti-correlated trajectory displaying the corresponding mirrored kinetic pattern. Time points are displayed with equal spacing, consistent with the structure of the iAMOPLS model, which captures temporal dynamics independently of the actual intervals between sampling times. Data are shown as mean ± SD (n = 3).

Despite the unequally spaced sampling intervals (0, 10, 30 and 90 min), the significant effect of time allowed well-defined temporal trajectories to be identified (Table S1). The three components described markedly different kinetics. Scores from the first predictive component, tp1, represented a progressive change over the time course (Fig. 2A), whereas tp2 followed bell-shaped profiles characteristic of transient responses (Fig. 2B). By contrast, scores from the third predictive component, tp3, described lower-amplitude changes with non-monotonic profiles (Fig. 2C).

Together, these predictive components associated with specific temporal behaviours provided a basis for ranking MS features according to their contribution to each kinetic pattern. Representative extracted ion chromatograms of variables associated with the tp1, and tp2 trajectories are shown in Figure S2. Annotation of the corresponding MS signals using SIRIUS (see Methods) enabled their assignment to putative metabolite classes and structures. Among the 863 PI and NI features displaying greater than 1.5-fold temporal variation, CANOPUS assigned 120 (13.9%) to lipid-related classes with high prediction confidence (≥ 0.80), including glycerophospholipids and glycoglycerolipids. However, several major lipid species, including MGDGs, a sphingolipid (GlcCer(t18:1/h16:0)), and a phosphatidylcholine (PC), showed little variation across the experimental time course (Fig. 3).

**Fig. 3.**
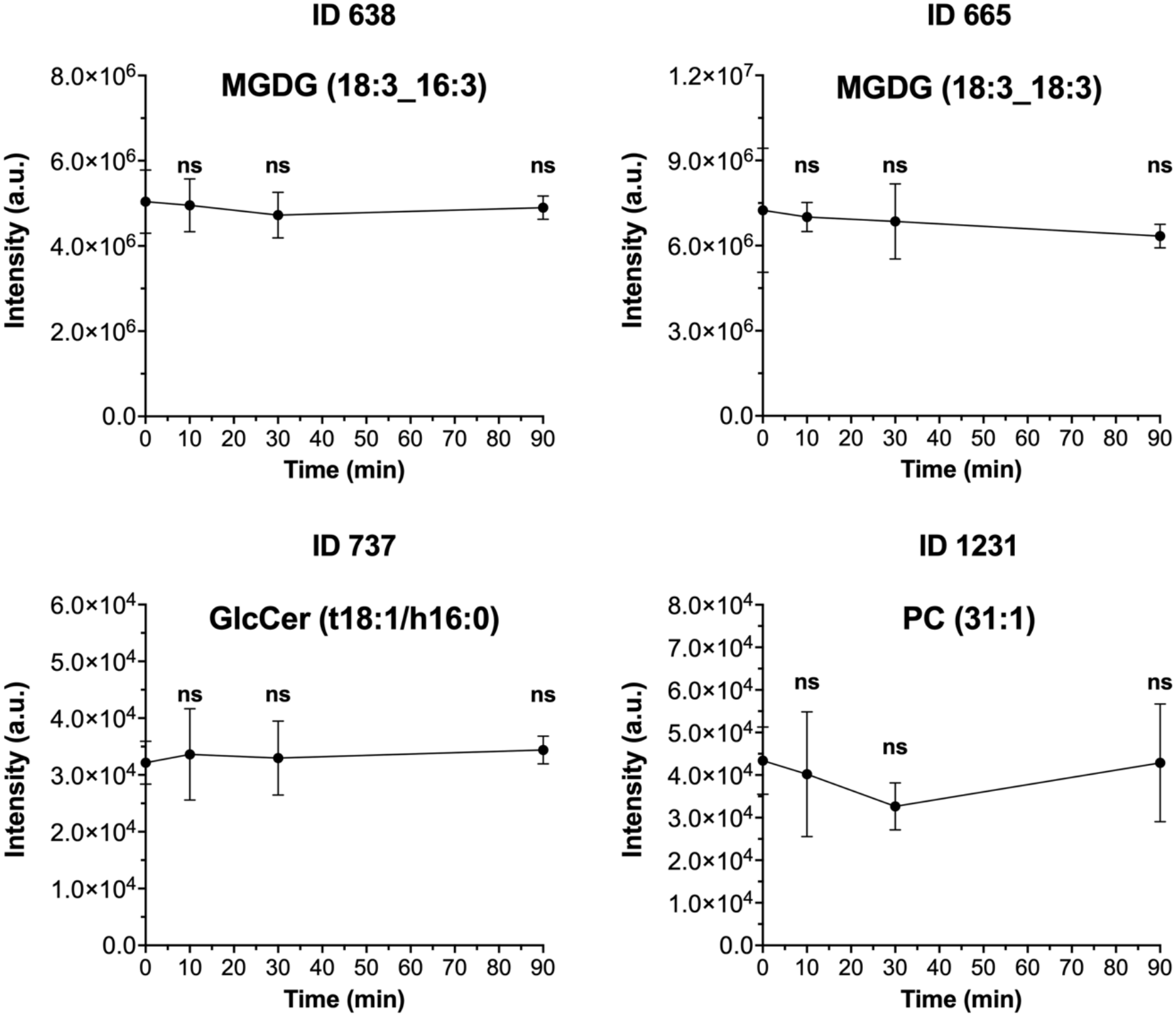
Representative lipid species showing limited temporal variation following wounding. Relative abundance of four putatively annotated lipid species, at 0, 10, 30, and 90 min following wounding, selected from the negative and positive ionisation datasets. Data are shown as mean ± SD, n = 3. Asterisks indicate data significantly different from WT unwounded veins (*, P < 0.05; **, P < 0.01; ****, P < 0.0001; Dunn’s Test of Multiple Comparisons).

### The tp1 trajectory

Next, we looked at molecules that contributed to the tp1 trajectory based on their corresponding predictive component loadings (pp1), i.e. MS features associated with a progressive response following wounding. To explore their structural relationships, feature-based molecular networking (FBMN) was performed (see methods). Using this approach, individual LC-MS features can be represented as nodes and connected according to the similarity of their MS² fragmentation patterns, enabling the grouping of structurally related metabolites in clusters. FBMN analysis of the features detected in the PI mode revealed clusters of structurally related molecules (Fig. S3). To highlight metabolites contributing to the tp1 trajectory, node sizes were scaled and gradient coloured according to the corresponding pp1 loading values. The same visualization strategy was also applied in the FBMN generated from the NI mode data (Fig. 4A).

**Fig. 4.**
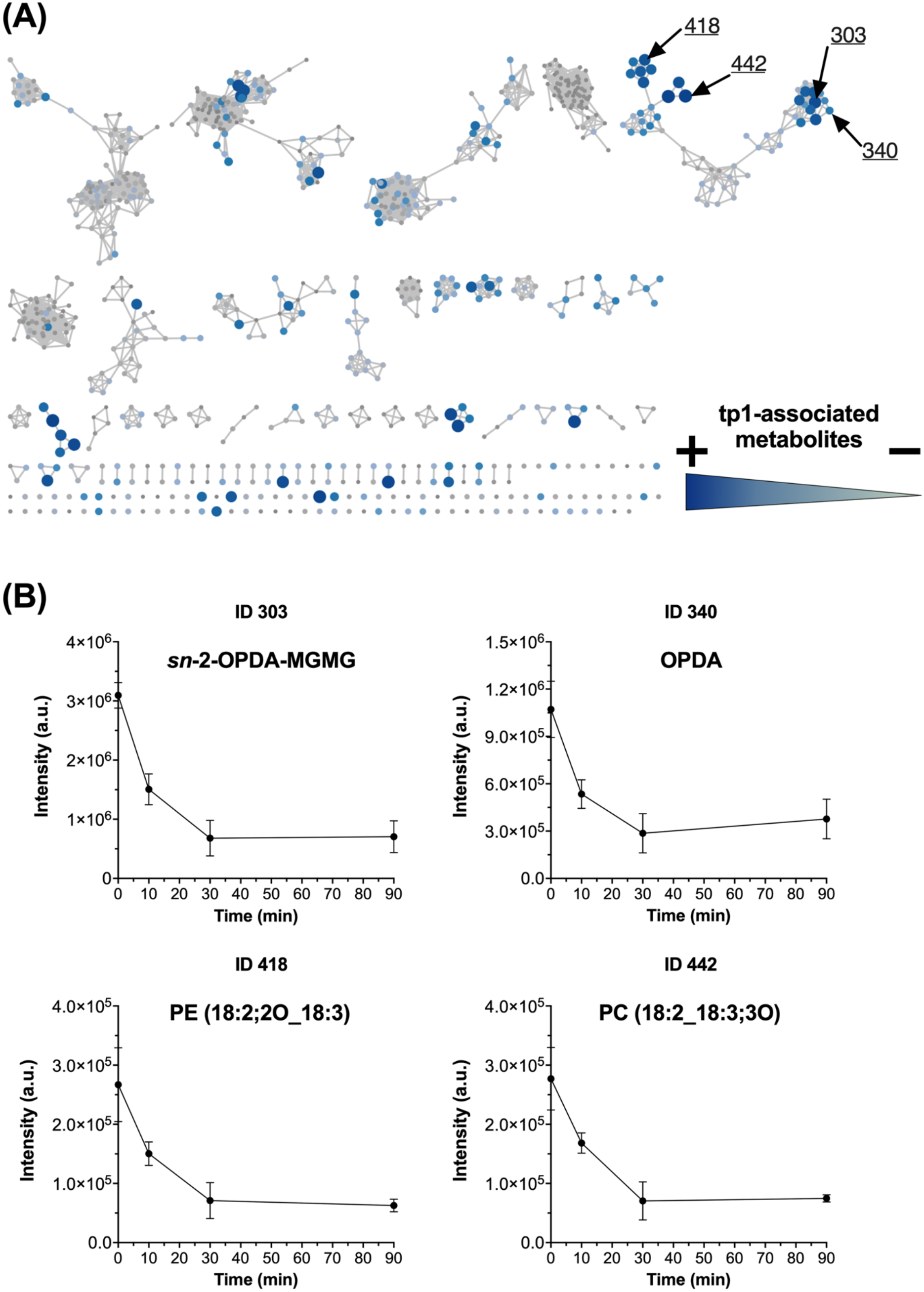
Highly ranked pp1 metabolites reveal coordinated changes in oxidised fatty acids and related lipid species following wounding. **(A)** Feature-based molecular networking of metabolites associated with the tp1 component in the negative ionisation dataset. Nodes represent detected LC–MS features and are coloured according to their pp1 loading, reflecting their contribution to tp1. A molecular cluster enriched in highly ranked pp1-associated features is highlighted, with arrows indicating selected metabolites further investigated in (B). **(B)** Semi-quantitative temporal profiles of representative highly ranked pp1-associated metabolites selected from the highlighted molecular cluster. Metabolites were prioritized according to their pp1 loading and putatively annotated using SIRIUS 6.1.1 as well as MS^2^ fragmentation interpretation (Fig S4). Despite belonging to distinct lipid classes, these metabolites displayed similar kinetics, revealing a coordinated depletion of oxidised lipid species during the early wound response. Data are shown as mean ± SD (n = 3).

As expected from Morin et al. (2023), clusters including relevant features were composed of *sn*-2-oxophytodienoic acid*-*monogalactosylmonoacylglycerol (*sn*-2-OPDA-MGMG) (ID 303) and unbound OPDA (ID 340) (Fig. 4B). Unexpectedly, a cluster comprising molecules annotated putatively as oxygenated phosphatidyl ethanolamine (PE) (ID 418) and an oxygenated phosphatidylcholine (PC) (ID 442) exhibited remarkably similar temporal profiles (Fig. 4B, and Table S2). The putative annotations of oxygenated phospholipids were supported by manual interpretation of their MS² fragmentation spectra (Fig. S4), following established approaches for the characterisation of oxidised PEs and PCs (Khoury et al., 2018). Despite belonging to different lipid classes, these metabolites showed similar kinetics, with a rapid decrease during the first 30 min following wounding and relatively low levels thereafter.

### The tp2 trajectory

The tp2 predictive component was of particular interest given the rapid and transient nature of known vascular wound responses (Morin et al., 2023). The intensities of the 20 features from tp2 with the highest positive and negative predictive component loadings (pp2) were normalized to their highest measured value allowing metabolites detected by MS at different intensity ranges to be directly compared according to their temporal profiles. The metabolites with the highest positive and negative pp2 loadings displayed highly similar temporal kinetics within each group (Fig. 5). ID 305 had the highest positive pp2 loading and was therefore the strongest contributor to the second predictive component among all ion features included in the metabolomic dataset. ID 305 was identified as JA-Ile using an authentic standard. Metabolites showing the opposite temporal profile i.e., decreasing at 10 min before returning towards their initial levels at later time points, were observed but not analysed in detail.

**Fig. 5.**
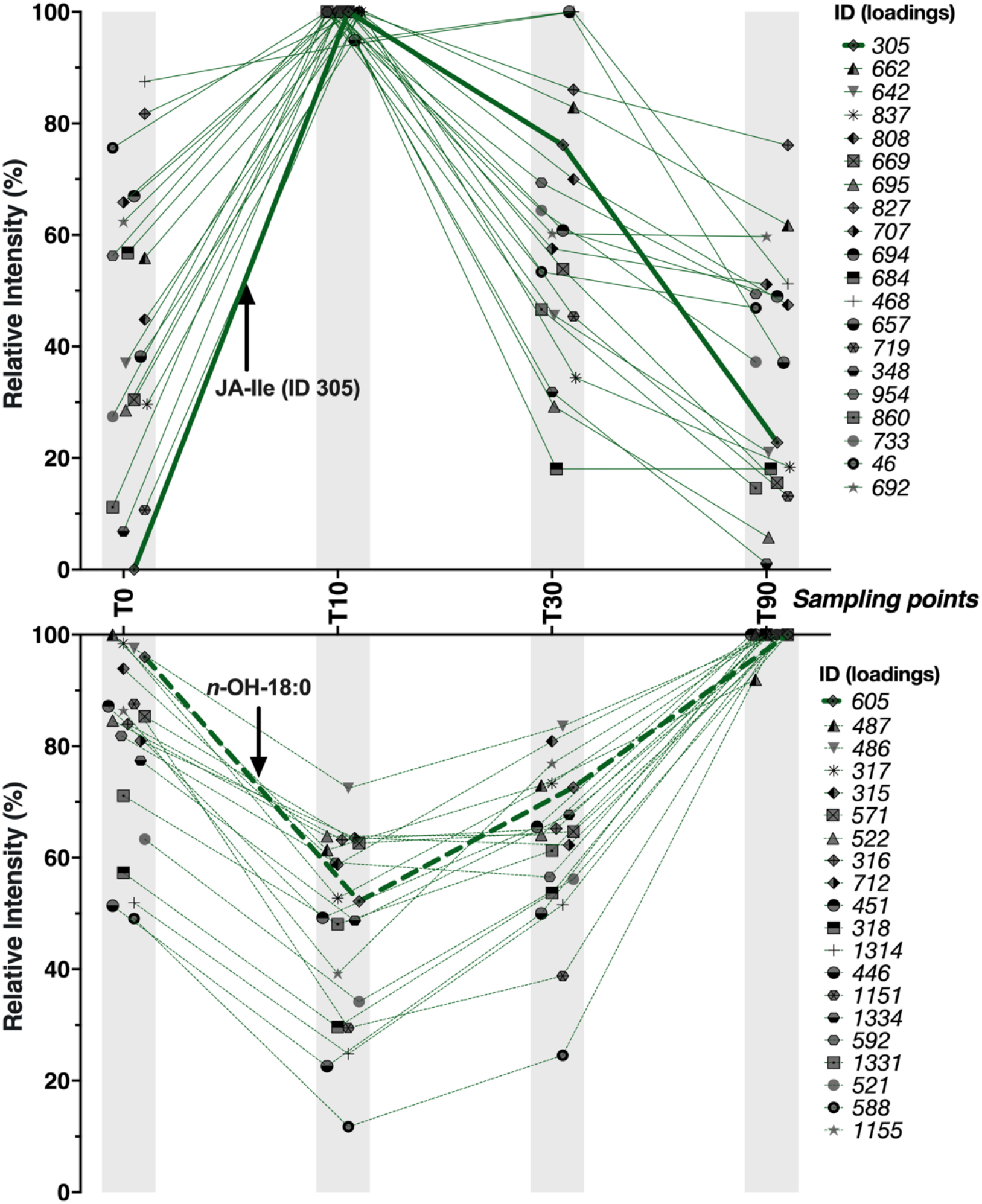
Temporal kinetics of the 20 metabolites with the highest positive and negative pp2 loadings. The upper panel shows the 20 metabolites with the highest positive pp2 loadings, whereas the lower panel shows the 20 metabolites with the highest negative pp2 loadings. Features are labelled according to their unique ID. Thick lines highlight the metabolites with the highest positive and negative pp2 loadings (ID 305 and ID 605, respectively). Notably, the highest-ranked positive feature (ID 305) was subsequently identified as JA-Ile (Fig. 1B) with pure standard, providing an independent biological validation of the iAMOPLS-based feature ranking. The highly ranked metabolite with the symmetrical response was putatively found to be a hydroxylated derivative of octadecanoic acid (ID 605). Relative intensities are normalized to the maximum value observed for each feature. Time points are displayed with equal spacing, consistent with the iAMOPLS trajectories shown in Fig. 2.

Several metabolites with high positive pp2 loadings were found in distinct molecular clusters in the negative ionisation FBMN (Fig. 6A), indicating that metabolites sharing similar temporal responses were not restricted to a single structural class. Three clusters containing highly ranked tp2-associated metabolites were investigated further (Fig. 6A). Representative metabolites were selected based on their pp2 ranking, and their structures were investigated through MS² fragmentation manual interpretation and SIRIUS-based molecular formula and structure prediction (Dührkop et al., 2019).

**Fig. 6.**
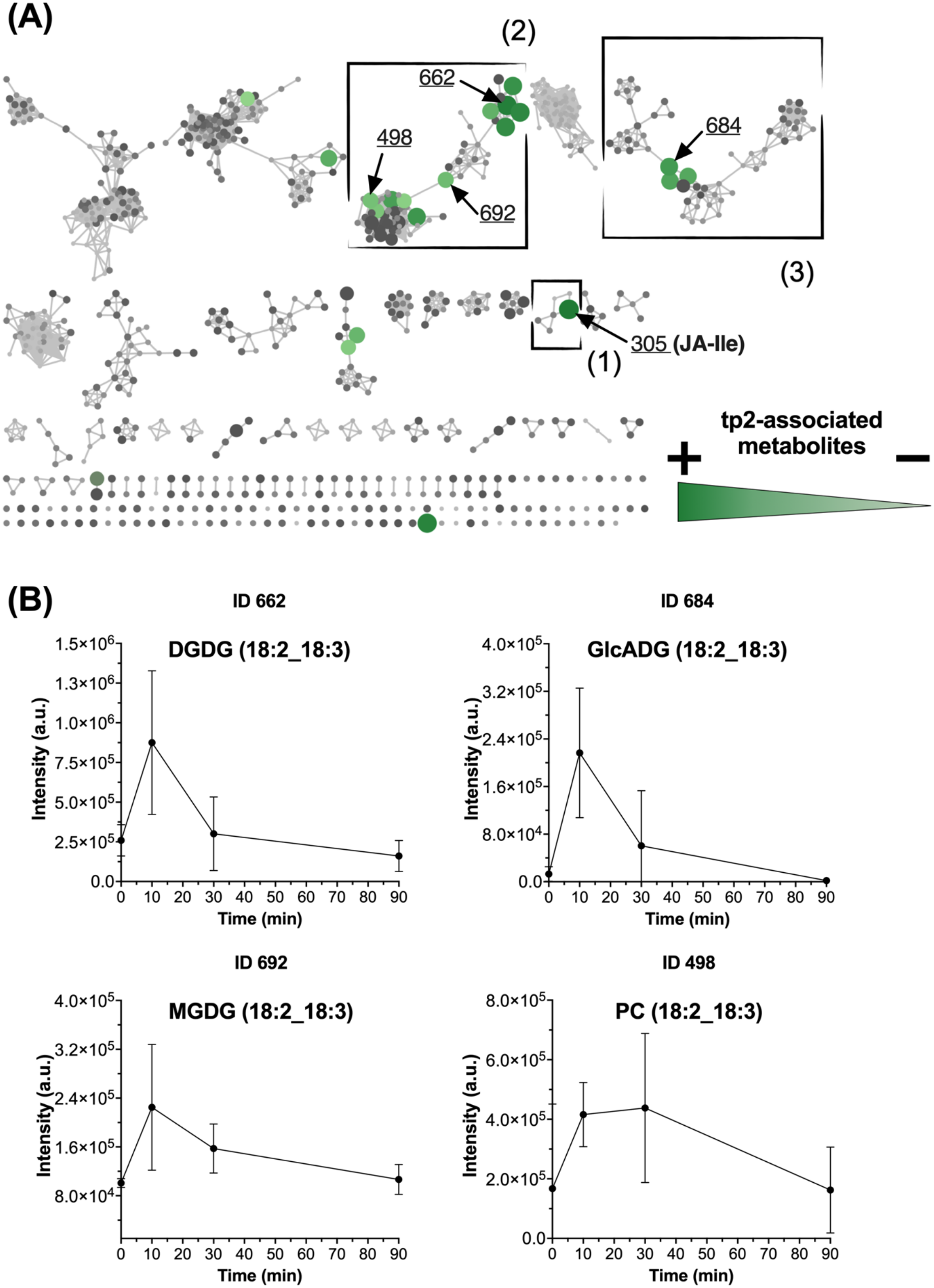
Highly ranked pp2 metabolites display JA-Ile-like temporal dynamics and indicate coordinated remodelling of 18:3-containing lipid pools. **(A)** Feature-based molecular networking of metabolites associated with the tp2 component in the negative ionisation dataset. Nodes represent detected LC–MS features and are coloured according to their pp2 loading, reflecting the strength of their association with tp2. Three molecular clusters enriched in highly ranked tp2-associated metabolites are highlighted (1–3), with representative subnetworks shown in the insets. **(B)** Semi-quantitative temporal profiles of representative metabolites selected from the highlighted molecular clusters. Metabolites were prioritized according to their pp2 loading and putatively annotated using SIRIUS 6.1.1 as well as MS^2^ fragmentation interpretation (Fig S5). Despite belonging to distinct lipid classes, these metabolites display highly similar temporal kinetics matching the tp2 trajectory and share diagnostic 18:3 acyl fragment ions at *m/z*: 277.21. Data are shown as mean ± SD (n = 3).

This analysis led to the putative annotation of lipids belonging to different classes, including digalactosyldiacylglycerol (DGDG 18:2_18:3, ID 662), monogalactosyldiacylglycerol (MGDG 18:2_18:3, ID 692), glucuronosyldiacylglycerol (GlcADG 18:2_18:3, ID 684) and phosphatidylcholine (PC 18:2_18:3, ID 498). Representative MS² fragmentation spectra supporting the putative annotation of these lipid species are presented in Fig. S5. Despite their structural differences, these metabolites displayed temporal profiles closely matching that of JA-Ile with a wound-induced increase followed by a subsequent decrease (Fig. 6B). Each of these molecules contained an 18:3 acyl group moiety with a specific MS^2^ fragment at *m/z* 277.2171 (Fig S5; Table S3). Several additional PCs were found highly ranked in pp2. However, some of these compounds did not all contained 18:3 (Fig S6). We noted that hydroxylated JA-Ile derivatives become prominent later in the wound response (Delfin et al., 2022); notably 12-OH-JA-Ile (ID 245) was detected in the present dataset only after 30 min.

### The tp3 trajectory

Although representative lipids associated with the tp3 trajectory exhibited contrasting temporal profiles (Fig. S7), statistical analysis revealed that differences between time points were largely non-significant. Consequently, tp3-associated metabolites were excluded from further investigation.

## Discussion

Electrical signals generated in response to wounding wild-type Arabidopsis plants initiate changes in the levels of JA-Ile, JA (jasmonic acid), OPDA and *sn*-2-OPDA-MGMG in primary veins remote from damage sites. These changes do not occur in plants unable to generate propagating electrical activity in response to wounding (Morin et al., 2023). Here, to reveal associations between chemically distinct molecules that would not necessarily emerge from pathway-centred analysis, we used untargeted temporal metabolomics combined with iAMOPLS and FBMN. The analyses used were unbiased, and the results obtained can be considered data-driven, without involving any prior kinetic constraints. For example, the model considers time as a qualitative factor without explicitly accounting for the chronological order of samples or the intervals between time points. No information on metabolite identity or MS² fragmentation was used in the modelling process. Subsequent structural annotation revealed that temporal responses to wounding involved several lipid classes, including glycerophospholipids and glycoglycerolipids. However, not all lipid species responded similarly. For example, the glucosylceramide GlcCer(t18:1/h16:0) showed little variation over the experimental time course (Fig. 3), revealing that wound-induced lipid remodelling is selective rather than uniform across lipid classes.

The tp1 and tp2 components accounted for 13.5% and 7.0% of variability respectively. While we cannot rule out some traffic of lipids through the xylem from sites of wounding to distal tissues, the progressive depletion of diverse lipids (e.g., Fig. 4 and Fig. S4) suggests that transport alone cannot account for the speed of the observed metabolic responses. The present findings indicate that the rapid metabolic response in veins distal to wounds involves multiple classes of lipids and is larger than expected.

### Oxygenated and non-oxygenated phospholipids

In the tp1 trajectory the levels of molecules either subside or increase over time following wounding. Remarkably, several of these molecules had previously been reported by Morin et al. (2023), such as OPDA, MGMGs including *sn*-2-OPDA-MGMG and *sn*-2-dnOPDA-MGMG, as well as oxygenated phospholipids. In our study, and in response to a distal wound stimulus, the levels of these oxidised lipids in veins species fell. By contrast, previous large-scale studies of lipid remodelling reported the accumulation of oxidised galactolipids and phospholipids within whole wounded leaves (Buseman et al., 2006; Vu et al., 2014). Although those publications provided a comprehensive description of lipid changes in wounded leaves, our work differs in essence by focusing on the response in distal veins that perceive, rather than generate, the wound signal. This shift from local damage responses to systemic vascular signalling uncovers lipid regulatory mechanisms that cannot be observed in wounded tissues alone.

Jasmonate synthesis is initiated in chloroplasts (Wasternack and Feussner, 2018). The finding of oxidised phosphatidylethanolamine (PE) species among the rapidly depleted tp1 lipids is notable because PE is largely absent from chloroplast membranes and is predominantly associated with extraplastidial membranes (Block et al., 2007). Some non-oxygenated phosphatidylcholine (PC) species showed no response to wounding (e.g. PC (31:1; Fig. 3), whereas PC 18:3/18:3 (ID 648) stands out because of its high initial abundance and progressive decrease, consistent with the tp1 trajectory (Fig. S6). Other, non-oxygenated PCs followed the tp2 trajectory (e.g. PC (18:2_18:3; Fig. 6). The oxygenated PC (18:2_18:3;3O) displayed a tp1 profile (Fig. 4). PC is thought to be absent from the inner envelope and thylakoids but abundant in the outer chloroplast envelope (Mackender & Leech, 1974; Botella et al., 2017). Our results therefore raise the possibility that part of the pre-existing oxidised lipid pool mobilized following wounding resides outside the chloroplast.

Oxygenated PE and PC are of particular interest since they affect membrane properties including bilayer thickness, lipid–protein interactions, membrane hydration and permeability, and phase organization (Jurkiewicz et al., 2012; Volinsky et al., 2013; Sankhagowit et al., 2016). Whether prolonged depletion of oxidised PC, PE and related species contributes to additional oxylipin production, restoration of membrane homeostasis, or preparation of distal tissues for subsequent direct attack remains unknown. We nevertheless speculate that vascular lipid bilayer properties are likely to change in response to arrival of electrical signals in leaves distal to wounds.

### Glycolipid remodelling in parallel to JA-Ile synthesis

JA-Ile was ranked as the strongest contributor to the tp2 temporal pattern. We were curious to know if other molecules followed a similar time-course, increasing up to the 10-minute time point then decreasing. As seen in Figure 6, not only did JA-Ile accumulate, but the levels of several non-oxidised lipids including MGDGs, DGDGs, and GlcADGs followed tp2 trajectories. Many of these species contain 18:3. However, we note that the presence of 18:3 acyl groups alone were not predictive of the coordinated temporal response observed for the highly ranked tp2 lipids. The association of specific 18:3-containing lipids with the tp2 trajectory therefore reflects selective lipid remodelling rather than a general response of 18:3-containing membrane lipids (Figs S5 and S6).

Extensive changes in galactolipid levels are known to occur in response to wounding. For example, 18:3- and 16:3-containing MGDG/DGDG are major components of Arabidopsis chloroplast membranes (Li-Beisson et al., 2013; Kobayashi, 2016). Pools of these lipids undergo extensive remodelling following stress and wounding (Buseman et al., 2006; Vu et al., 2014). Their presence in our analyses is therefore not unexpected; their coordinated behaviour following systemic wounding is the potentially important observation. Galactolipids, and in particular the MGDG:DGDG ratio, help to structure thylakoids (Mazur et al., 2019) and changes in their relative levels can activate jasmonate synthesis (Lin et al., 2016; Yu et al., 2020). Jasmonate signalling has also been shown to regulate sphingolipid desaturation during cold stress (Huang et al., 2025), highlighting the reciprocal relationships between jasmonate signalling and membrane lipid metabolism.

MGMGs are among the galactolipids that form non-bilayer phases which can be sensitive to changes in ionic strength and pH (Demé et al., 2014; Garab et al., 2017). By regulating substrate accessibility lipid phase changes occurring in response to wound-triggered electrical signals could, in theory, alter the physical organization of lipids necessary for JA-Ile synthesis (for example OPDA-MGMGs; Morin et al., 2023). While such a mechanism might underlie the rapid initiation of lipid mobilization, it does not explain why several oxidised lipid pools continue to decrease or remain depleted long after the initial JA-Ile burst. The persistence of lipid changes after the JA-Ile transient shows that long-distance wound signalling induces an unexpectedly broad metabolic state in the distal vasculature.

GlcADGs (IDs 657, 684, 719) are of particular interest as their levels parallel those of JA-Ile. GlcADG levels are very low in healthy plants, but these lipids accumulate upon phosphate starvation (Okazaki et al., 2013). The present findings show that an acute stress (wounding) can trigger the transient accumulation and subsequent turnover of these lipids. While the levels of oxygenated PE and PC decrease, GlcADGs increase transiently. It is conceivable that these lipids transiently replace phospholipids mobilised in response to the arrival of wound-response electrical signals.

### Summary

From an analytical perspective the methods used herein are of potential interest in a broad range of mass spectrometry-based studies including in the rapidly developing field of lipidomics (Gutbrod and Dörmann, 2026). Specifically, the integration of untargeted metabolomics, iAMOPLS and molecular networking demonstrates the value of data-driven analytical approaches for identifying coordinated responses among structurally distinct metabolites. The present study shows that, far from sites of wounding, the JA-Ile burst is associated with a broad and persistent reorganization of vascular lipid composition.

The results herein now allow us to begin comparing wound-response lipid patterns in wounded tissues with those in tissues distal to wounds. Intense non-enzymatic and enzymatic lipid oxidation takes place within wounded leaves (Mueller, 2004) and, independently of jasmonate synthesis, the oxygenation of essential fatty acids like 18:3 plays a key role in plant defence (Jimenez-Aleman et al., 2026). Buseman et al. (2006) and Vu et al. (2014) found increased levels of oxidised phospholipids and galactolipids in wounded foliage. By contrast, we observed that levels of these lipids decreased in vascular tissues distal to wounds. A potential limitation of this study is how much of the lipid remodelling observed is due to the activity of jasmonates? Due to the fact that JA-Ile acts through de-repressing transcription (Howe et al., 2018) we assume that jasmonate signalling would be negligible at least up to 10-minutes post-wounding. Already at this timepoint, considerable effects on lipid pools were observed.

In addition to initiating jasmonate synthesis, lipid remodelling might affect ion and proton transport, potentially controlling the refractory times of electrical signals. Whether the changes in lipid levels we observed contribute to membrane reorganization, production of additional signalling molecules, or preparation of distal tissues for subsequent stress remains to be determined. These and other hypotheses will now need testing. In particular, the extensive remodelling of lipids that control membrane properties, as well as the changes in the levels of non-bilayer lipids which might undergo phase changes (Morin et al., 2023), needs further investigation. Finally, textbook illustrations of hormone synthesis may in some cases mask the fact that remarkably broad changes in metabolism are initiated at the same time as hormone synthesis is triggered.

## Author contributions

HM performed biological experiments and sample preparation. HM and RMG performed analytical experiments. JB performed statistical modelling on MS-based metabolomics data. HM and JB analysed the data and HM, JB J-LW and EEF interpreted the data. HM, RMG, JB J-LW and EEF wrote the paper. This work was supported by Swiss National Science Foundation grants 31003A_163424 (to J-LW and EEF) and 31003A_175566 (to EEF).

## Data availability

The processed metabolomics datasets, including metabolite annotations and iAMOPLS statistical results (Excel format), tandem mass spectrometry (MS/MS) spectra acquired in positive and negative ionisation modes (MGF format), GNPS feature-based molecular networking (FBMN) results, and SIRIUS annotation project files, are publicly available in the Zenodo repository (DOI: 10.5281/zenodo.23662676).

