## Supplementary Information for "Extensive lipid remodelling in the veins of a wounded plant"

### Supporting information

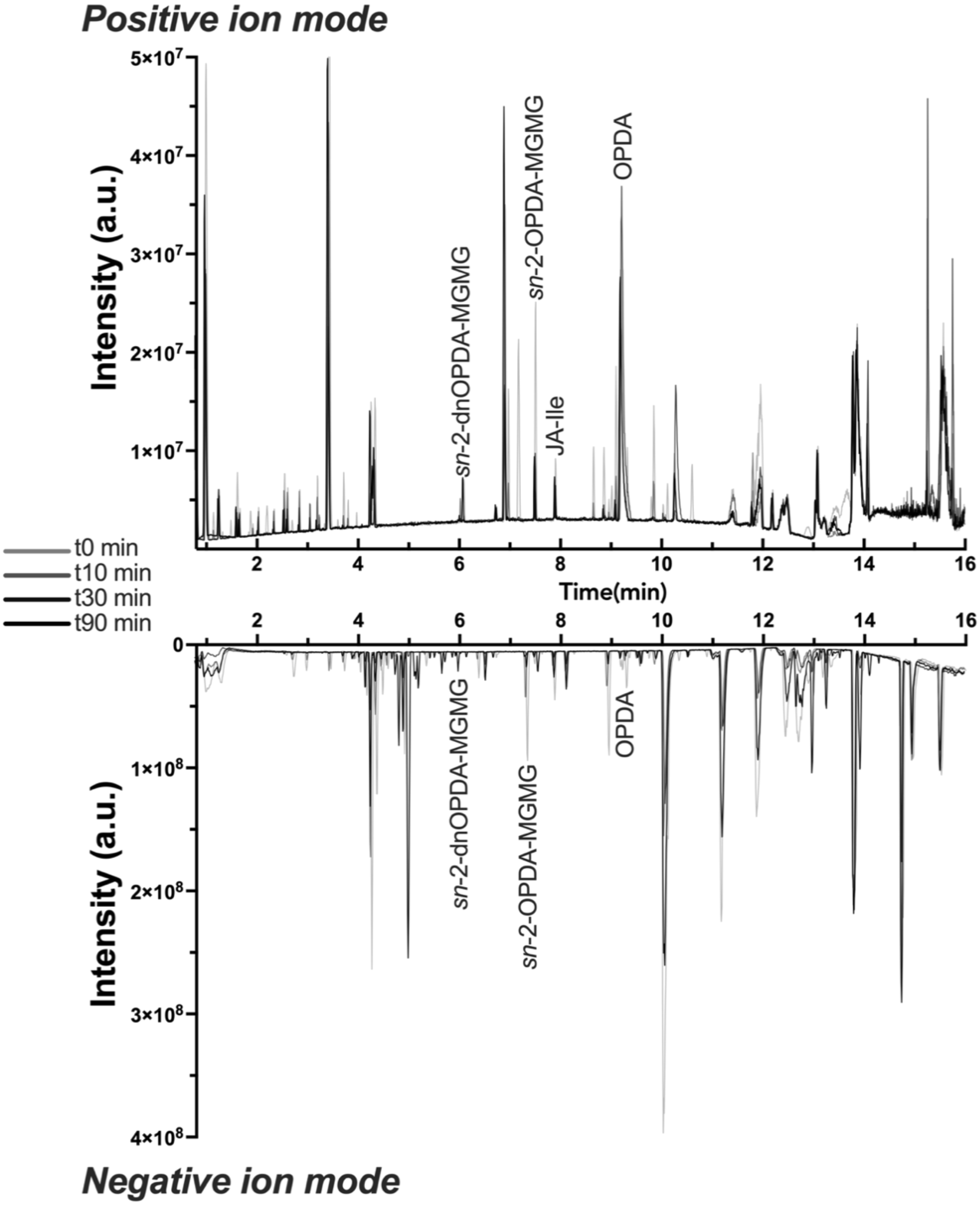

**Fig. S1. UHPLC-HRMS metabolite profiling of veins distal to wounds.** Representative chromatograms of distal vein extracts acquired in positive and negative ionisation modes at the different sampling time points following wounding. These acquisitions provided the complementary metabolic coverage and were merged in the iAMOPLS model. Jasmonate-related metabolites characterized in Fig. 1 are highlighted as reference markers. For clarity, chromatograms from a single biological replicate are shown at each time point.

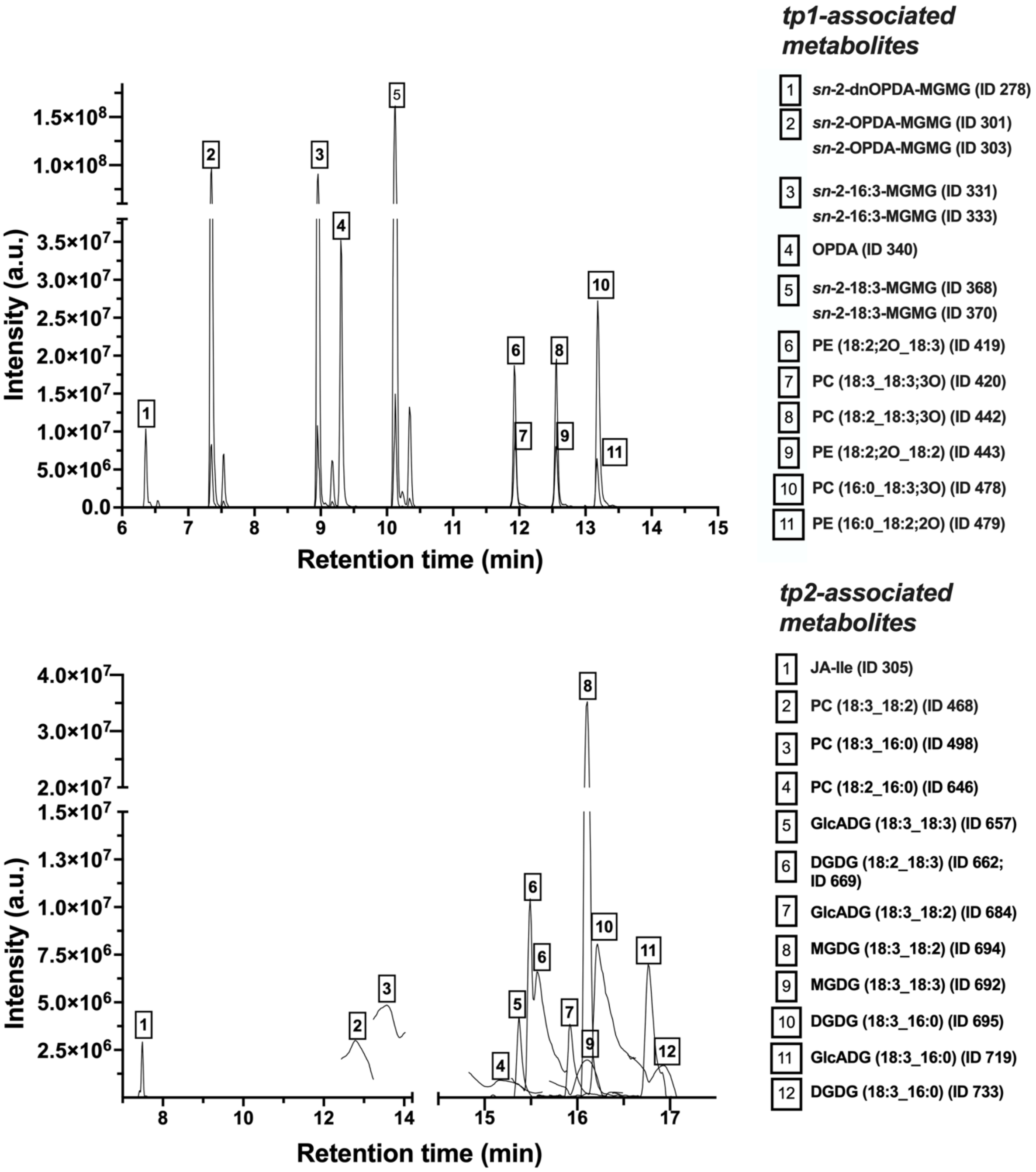

**Fig. S2. Representative metabolites in the tp1 and tp2 temporal trajectories.**

Extracted ion chromatograms (XICs) of representative metabolites contributing strongly to the tp1 (upper panel) and tp2 (lower panel) predictive components highlighted by iAMOPLS analysis of distal primary vein extracts. XICs were obtained from representative biological samples analysed in negative ionisation mode. Numbered labels correspond to the metabolite annotations shown alongside each chromatogram. For clarity, chromatographic traces are displayed within a restricted retention-time window around each peak apex. Metabolite annotations are putative unless otherwise indicated; JA-Ile and compounds marked with an asterisk in Table S1and S2 were annotated according to the confidence levels described in the Methods.

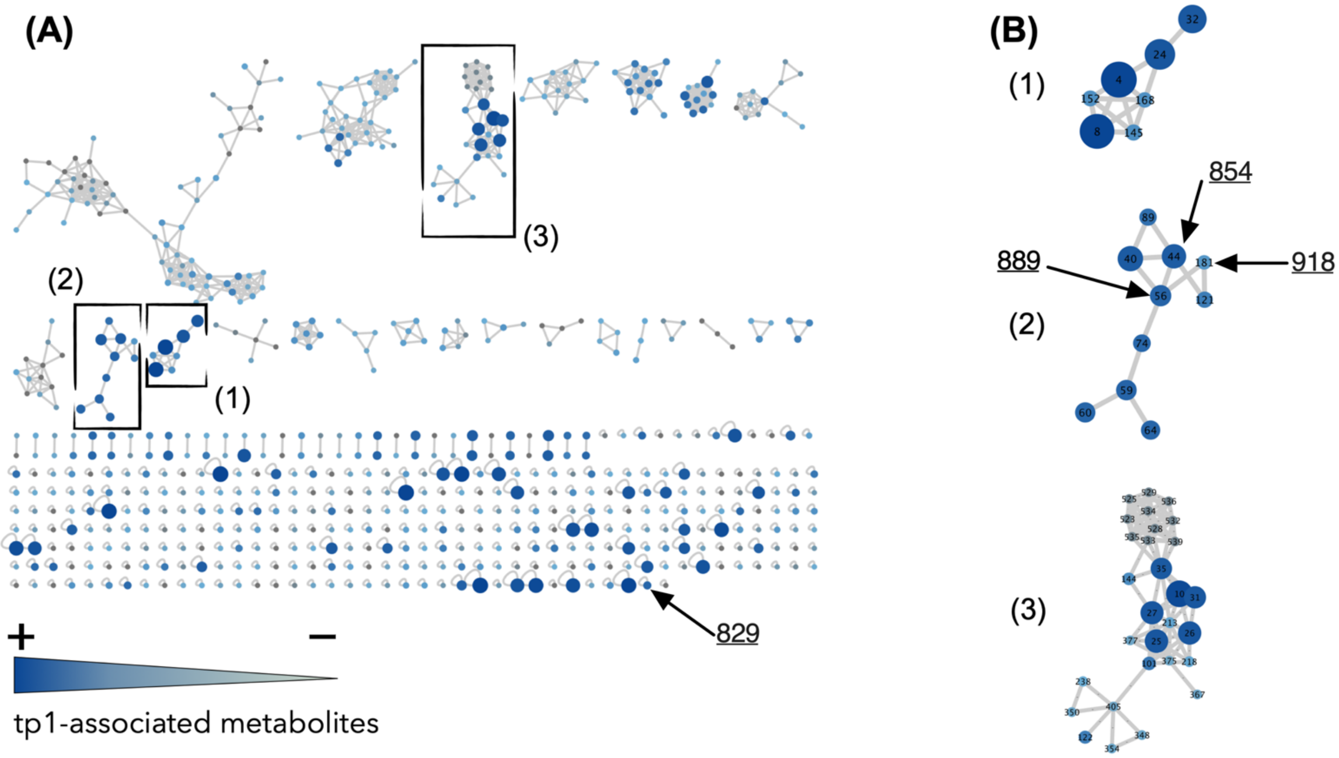

**Fig. S3. Feature-based molecular networking of tp1-associated metabolites in positive ionisation mode.**

**(A)** Feature-based molecular networking was used to visualize metabolites associated with the iAMOPLS-derived tp1 component in the positive ionisation dataset. Nodes represent detected LC–MS/MS features and are coloured and sized according to their pp1 loading, with darker blue indicating stronger positive associations. **(B)** Molecular clusters containing highly ranked tp1-associated features are highlighted in the network, with representative subnetworks shown in the insets. Cluster 2 contains putatively annotated aliphatic isothiocyanates.

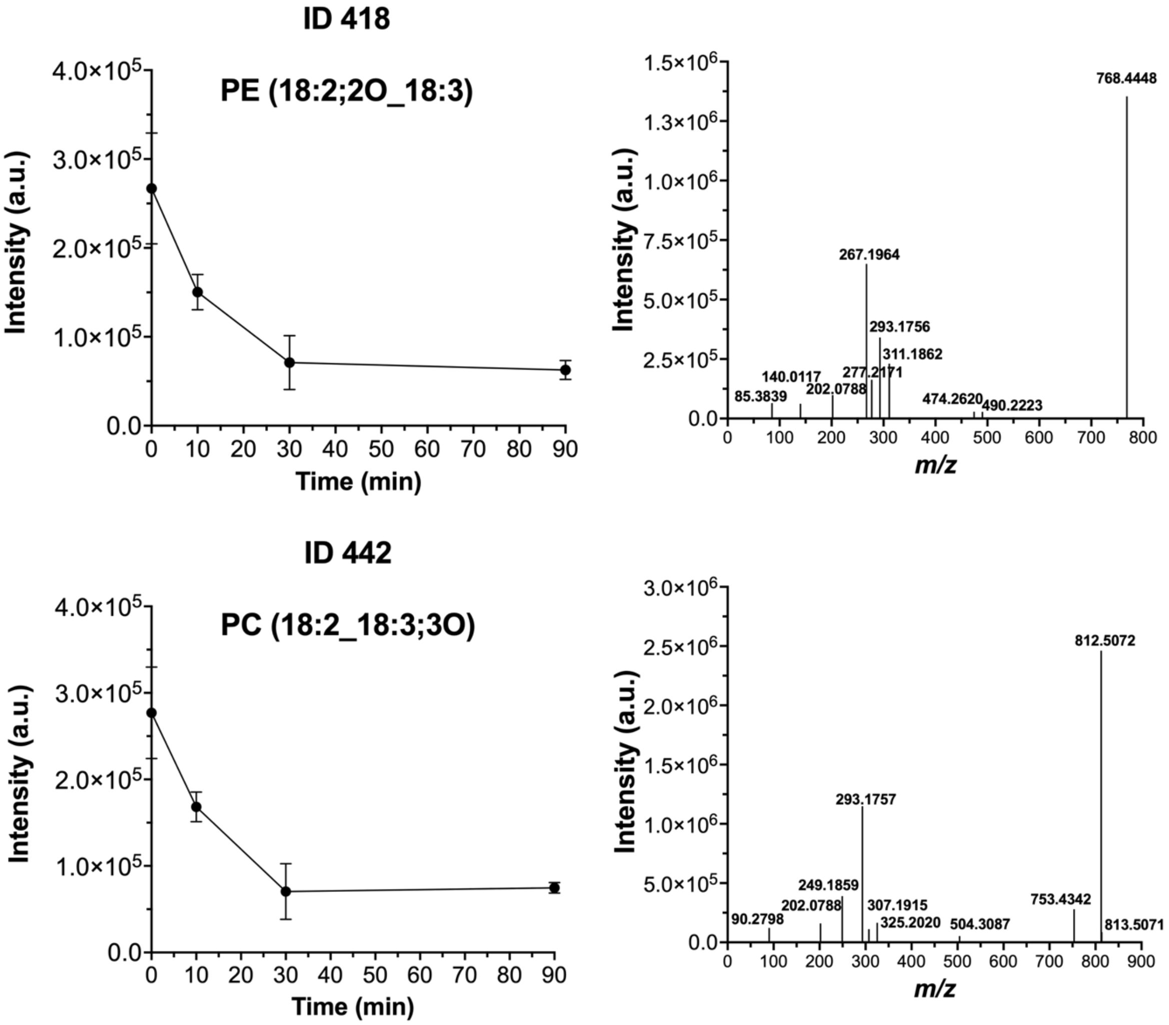

**Fig. S4. Temporal kinetics and $MS^2$ spectra of selected oxidised phospholipids.**
Semi-quantitative profiles of putative PE (18:2;2O_18:3) and PC (18:2_18:3;3O) are shown as mean ± SD (n = 3), together with their corresponding $MS^2$ spectra.

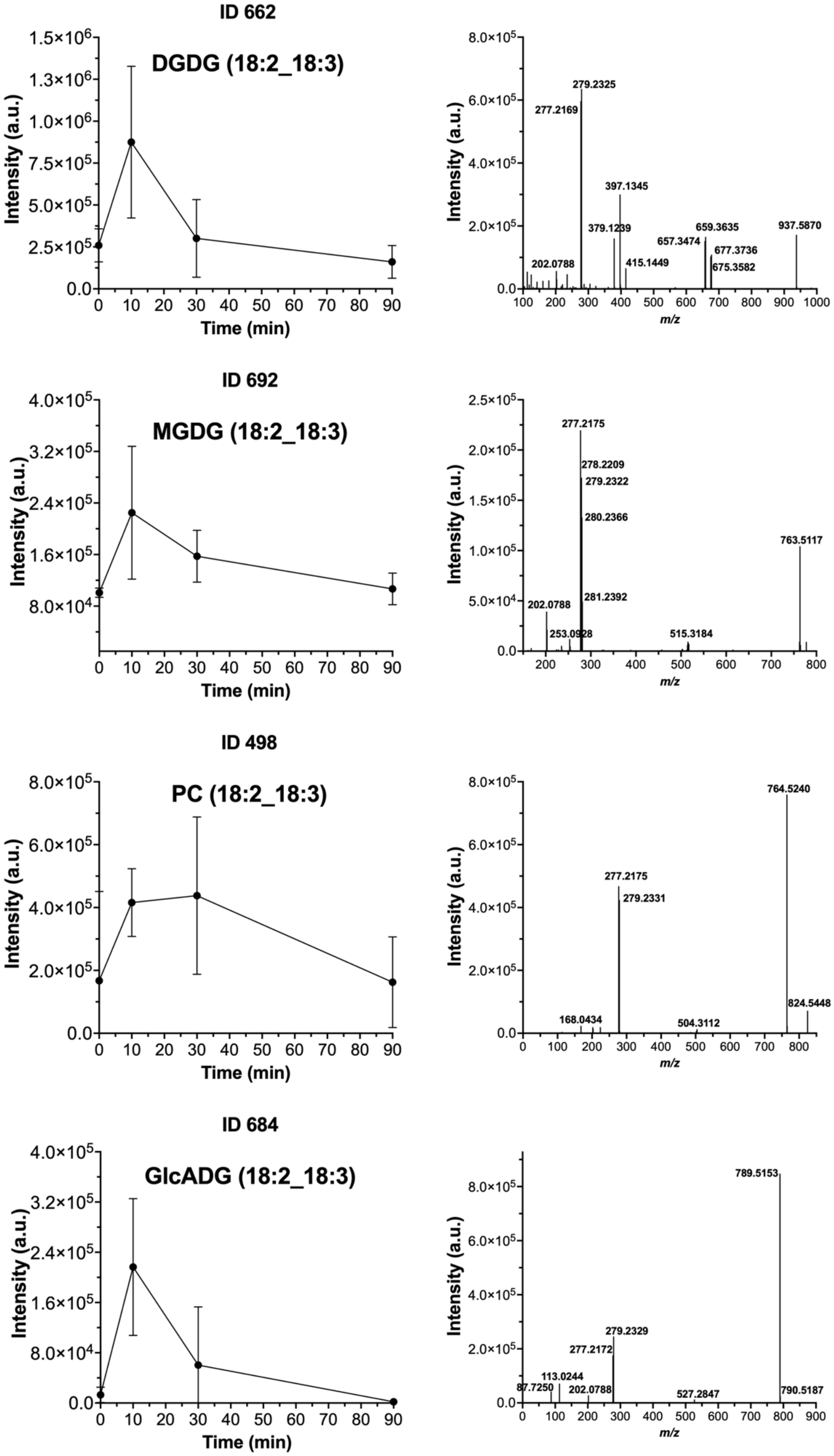

**Fig. S5. Temporal kinetics and $MS^2$ spectra of selected putative 18:3-containing lipids.** Semi-quantitative profiles are shown as mean ± SD (n = 3). $MS^2$ spectra highlight the shared 18:3 acyl moiety at *m/z*: 277.2172.

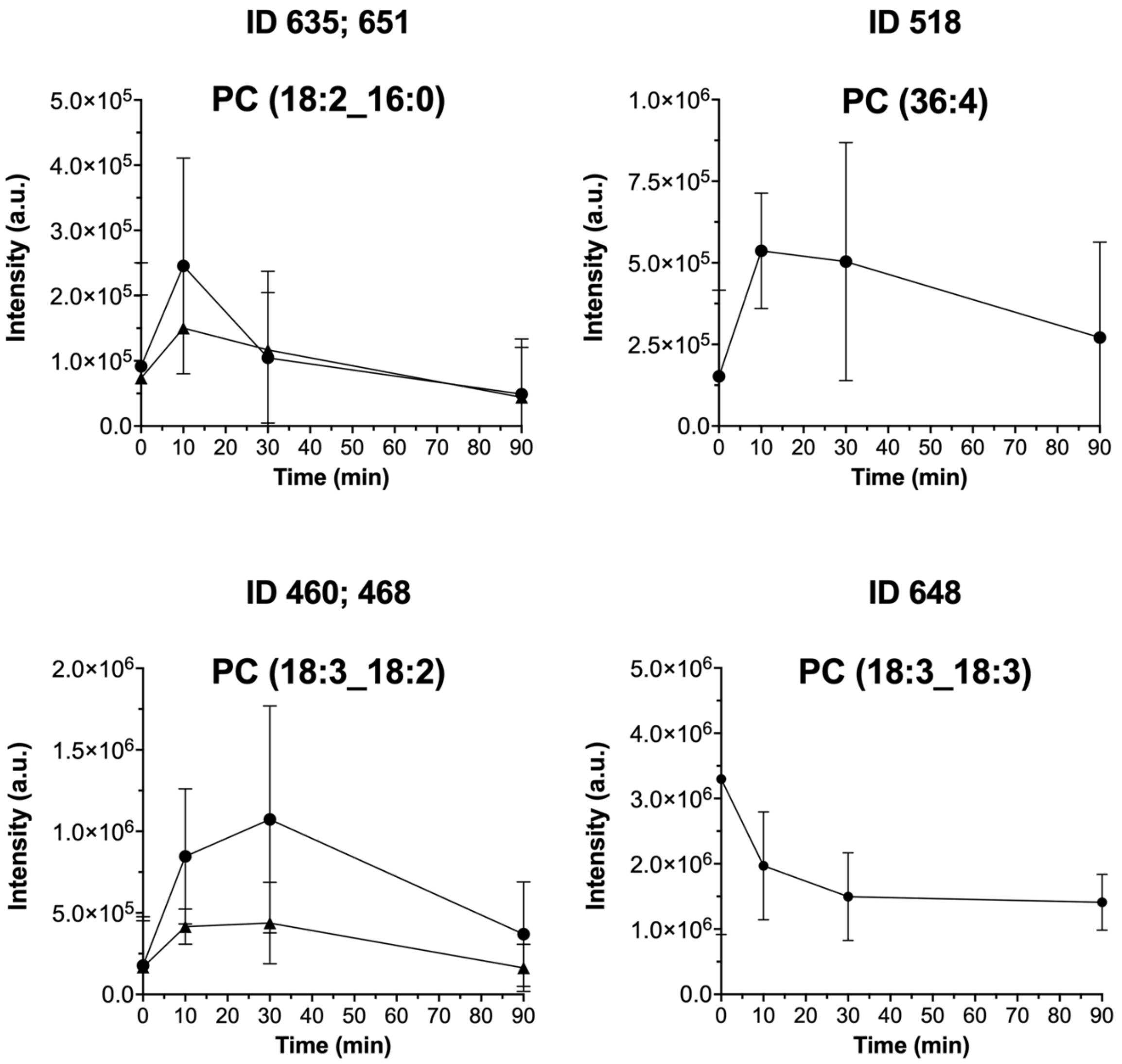

**Fig. S6. Temporal kinetics of selected phosphatidylcholine (PC) species in distal vascular tissue following wounding.**
Relative abundances were measured at 0, 10, 30 and 90 min after wounding. Two isomeric forms were detected for PCs containing two different fatty acyl chains and are shown separately. PC 36:4 is kept at the sum-composition level because the MS/MS data do not allow us to assign the acyl composition unambiguously. Data are shown as mean ± SD, $n = 3$.

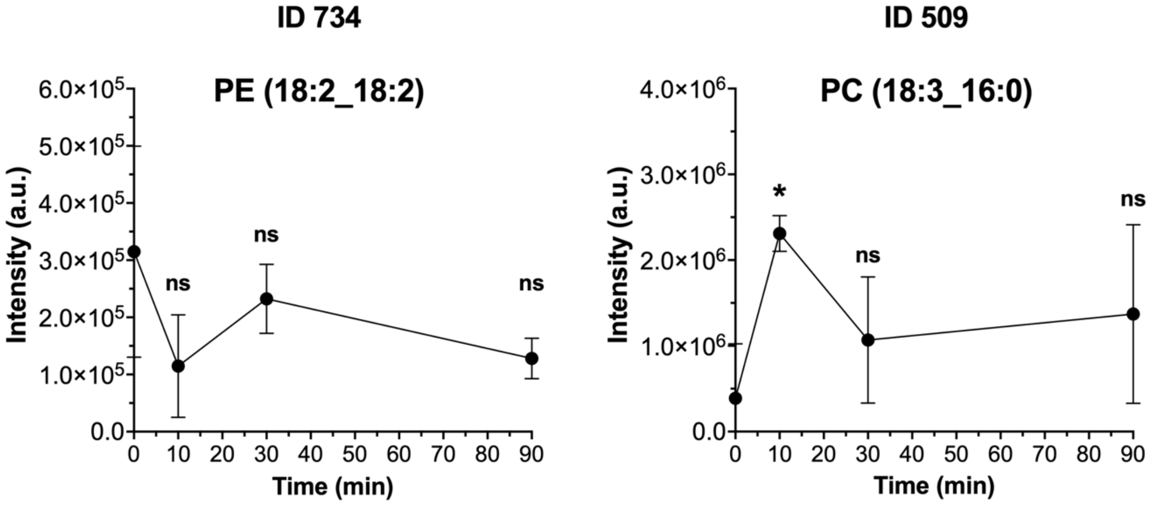

**Fig. S7. Representative phospholipids associated with the tp3 temporal component.** Semi-quantitative temporal profiles of putatively annotated PE (18:2_18:2) and PC (18:3_16:0), illustrating opposing oscillating temporal responses associated with tp3. Data are shown as mean ± SD ($n = 3$). Asterisks indicate data significantly different from WT unwounded veins (*, $P < 0.05$; **, $P < 0.01$; ****, $P < 0.0001$; Dunn's Test of Multiple Comparisons).

| iAMOPLS | 3 pred + 1 ortho | | | |
|---|---|---|---|---|
| ANOVA decomposition | Time | Residuals | | |
| Relative Sum of Squares NEG | 51,43% | 48,57% | | |
| Relative Sum of Squares POS | 41,84% | 58,16% | | |
| *p*-value | 0,1% | | | |
| OPLS model | $R^2$ | 96,77% | | |
| *p*-value | | 0,1% | | |
| Time | POS | NEG | | |
| RSR | 2,054 | 1,658 | | |
| *p*-value | <0,1% | 0,3% | | |
| **Effect-Block** | tp1 | tp2 | tp3 | to |
| Time-NEG | 56,68% | 50,76% | 38,03% | 12,85% |
| Time-POS | 42,12% | 46,05% | 55,20% | 22,85% |
| Residuals-NEG | 0,66% | 1,84% | 3,40% | 26,41% |
| Residuals-POS | 0,54% | 1,35% | 3,36% | 37,89% |
| %Var | 13,50% | 7,047% | 4,232% | 10,94% |

**Table S1. Performance and variance decomposition of the iAMOPLS model.**
Summary of the iAMOPLS model integrating positive and negative ionisation LC–MS datasets. ANOVA decomposition shows the proportion of variance attributed to Time and Residuals variation in each ionisation mode. The significance and performance of the resulting OPLS model are reported together with the relative contributions of its components. Scores on successive predictive components tp1, tp2 and tp3 represent distinct temporal patterns associated with the wound response, whereas to represents an orthogonal component summarizing variation not associated with Time. The proportion of total variance explained by each component is indicated as %Var.

| pp1 rank | IDs | Annotation | *m/z* | Molecular Formula | Adduct form | RT (min) | $MS^2$ |
|---|---|---|---|---|---|---|---|
| **1** | 442 | **PC (18:2_18:3;3O)** | 812.5081 | $C_{44}H_{78}NO_{11}P$ | $[M-CH_3]^-$ | 12.56 | 325.202; 293.176; 279.233 |
| **2** | 420 | **PC (18:3_18:3;3O)** | 810.4923 | $C_{44}H_{76}NO_{11}P$ | $[M-CH_3]^-$ | 11.94 | 325.202; 293.176; 279.233 |
| **10** | 303 | ***sn*-2-OPDA-MGMG*** | 573.2318 | $C_{27}H_{44}O_{10}$ | $[M+FA-H]^-$ | 7.36 | 291.197; 273.187 |
| **17** | 418 | Isotopologue of ID 419 | 769.4486 | - | | | |
| **18** | 478 | **PC (16:0_18:3;3O)** | 788.5081 | $C_{42}H_{78}NO_{11}P$ | $[M-CH_3]^-$ | 13.17 | 325.202; 293.176; 255.233 |
| **19** | 301 | ***sn*-2-OPDA-MGMG*** | 527.2860 | $C_{27}H_{44}O_{10}$ | $[M-H]^-$ | 7.36 | 291.197; 273.187 |
| **20** | 419 | **PE (18:2;2O_18:3)** | 768.4453 | $C_{41}H_{72}NO_{10}P$ | $[M-H]^-$ | 11.93 | 311.186; 293.176; 277.217 |
| **23** | 333 | ***sn*-2-16:3-MGMG** | 531.2811 | $C_{25}H_{42}O_9$ | $[M+FA-H]^-$ | 8.97 | 249.186 |
| **25** | 444 | Isotopologue of ID 443 | 771.4644 | - | | | |
| **27** | 278 | ***sn*-2-dnOPDA-MGMG*** | 545.2604 | $C_{25}H_{40}O_{10}$ | $[M+FA-H]^-$ | 6.37 | 263.165; 245.154 |
| **29** | 370 | ***sn*-2-18:3-MGMG*** | 559.3124 | $C_{27}H_{46}O_9$ | $[M+FA-H]^-$ | 10.13 | 277.217 |
| **30** | 443 | **PE (18:2;2O_18:2)** | 770.4611 | $C_{41}H_{74}NO_{10}P$ | $[M-H]^-$ | 12.56 | 311.186; 293.176; 279.233 |
| **34** | 331 | ***sn*-2-16:3-MGMG** | 485.2755 | $C_{25}H_{42}O_9$ | $[M-H]^-$ | 8.96 | 249.186 |
| **39** | 481 | Isotopologue of ID 479 | 747.4647 | - | | | |
| **42** | 368 | ***sn*-2-18:3-MGMG*** | 513.3068 | $C_{27}H_{46}O_9$ | $[M-H]^-$ | 10.13 | 277.217 |
| **44** | 479 | **PE (16:0_18:2;2O)** | 746.4614 | $C_{39}H_{74}NO_{10}P$ | $[M-H]^-$ | 13.19 | 311.186; 293.176; 255.233 |

**Table S2. Chromatographic and $MS^2$-based annotation of highly pp1-correlated features from the negative ionisation molecular network.**

Features are ranked according to their pp1 score (contribution to tp1) and listed with *m/z*, retention time, molecular formula, annotation confidence (SIRIUS 6.1.1), and characteristic $MS^2$ fragments. Highly ranked features included OPDA and *sn*-2-OPDA-MGMG, together with putatively annotated oxidised phospholipids and other lipid species. Several of these metabolites displayed the progressive depletion characteristic of the negative tp1 trajectory and were further investigated in Fig. 4. Features marked with an asterisk were confirmed using authentic standards.

#### Cluster 1

| pp2 rank | IDs | **Annotation** (confidence) | *m/z* | Adduct form | RT (min) | Molecular Formula | $MS^2$ |
|---|---|---|---|---|---|---|---|
| **1** | 305 | **JA-Ile * (0.955)** | 322.2023 | $[M-H]^-$ | 7.51 | $C_{18}H_{29}NO_4$ | 202.079; 130.087 |

#### Cluster 2

| pp2 rank | IDs | **Annotation** (confidence) | *m/z* | Adduct form | RT (min) | Molecular Formula | $MS^2$ |
|---|---|---|---|---|---|---|---|
| **2** | 662 | **DGDG (18:2_18:3)** (0.502) | 983.5936 | $[M+FA-H]^-$ | 15.49 | $C_{51}H_{86}O_{15}$ | 397.135; 279.233; 277.217 |
| **4** | 669 | **DGDG (18:2_18:3)** (0.537) | 983.5937 | $[M+FA-H]^-$ | 15.56 | $C_{51}H_{86}O_{15}$ | 397.135; 279.233; 277.217 |
| **5** | 695 | **DGDG (18:3_16:0)** (0.670) | 959.5943 | $[M+FA-H]^-$ | 16.24 | $C_{49}H_{86}O_{15}$ | 397.135; 279.233; 277.217 |
| **6** | 707 | Similar to ID 707 | 959.5943 | $[M+FA-H]^-$ | - | | |
| **7** | 694 | **MGDG (18:3_18:2)** (0.203) | 823.5476 | $[M+FA-H]^-$ | 16.10 | $C_{45}H_{78}O_{10}$ | 515.323; 279.233; 277.217 |
| **9** | 468 | **PC (18:3_18:2)** (0.446) | 824.5444 | $[M+FA-H]^-$ | 12.89 | $C_{44}H_{78}NO_8P$ | 764.524; 279.233; 277.218 |
| **13** | 733 | **DGDG (18:3_16:0)** (0.677) | 959.5941 | $[M+FA-H]^-$ | 16.93 | $C_{49}H_{86}O_{15}$ | 397.135; 277.217; 255.233 |
| **15** | 692 | **MGDG (18:3_18:3)** (0.773) | 821.5416 | $[M+FA-H]^-$ | 16.12 | $C_{45}H_{76}O_{10}$ | 515.323; 279.233; 277.217 |
| **16** | 498 | **PC (18:3_16:0)** (0.390) | 800.5445 | $[M+FA-H]^-$ | 13.48 | $C_{42}H_{78}NO_8P$ | 740.523; 277.217; 255.233 |
| **17** | 646 | **PC (18:2_16:0)** (0.390) | 802.5599 | $[M+FA-H]^-$ | 15.12 | $C_{42}H_{80}NO_8P$ | 742.539; 279.233; 255.233 |
| **19** | 693 | Similar to ID 692 | 822.5447 | Unknown | - | | |

#### Cluster 3

| pp2 rank | IDs | **Annotation** (confidence) | *m/z* | Adduct form | RT (min) | Molecular Formula | $MS^2$ |
|---|---|---|---|---|---|---|---|
| **8** | 684 | **GlcADG (18:3_18:2)** (0.392) | 789.5156 | $[M-H]^-$ | 15,93 | $C_{45}H_{74}O_{11}$ | 529.302; 527.285; 279.233; 277.217 |
| **10** | 657 | **GlcADG (18:3_18:3)** (0.116) | 787.4999 | $[M-H]^-$ | 15,38 | $C_{45}H_{72}O_{11}$ | 527.286; 277.217 |
| **11** | 719 | **GlcADG (18:3_16:0)** (0.216) | 765.5155 | $[M-H]^-$ | 16,78 | $C_{43}H_{74}O_{11}$ | 527.286; 277.217; 255.233 |

**Table S3. Chromatographic and $MS^2$-based annotation of highly pp2-correlated features from the negative ionisation molecular network**

Features are ranked by their pp2 loading (contribution to tp2) and listed with *m/z*, retention time, molecular formula, annotation confidence (SIRIUS 6.1.1), and $MS^2$ fragments for clusters 1–3. JA-Ile appears as rank 1 in cluster 1. Features marked with an asterisk were confirmed with pure standards. Most high-ranking features shared an 18:3 acyl moiety despite distinct lipid backbones and included glucuronidated species that, to our knowledge, have not been reported previously.
